# WHOLE-ORGANISM PHENOMICS FOR DEVELOPMENTAL AND REPRODUCTIVE TOXICITY SCREENING

**DOI:** 10.64898/2026.12.02.770723

**Authors:** Marie Pierron, Elena Katsyuba, Alexandre Vaudano, Catherine Jaussely, Morgane Bourgeois, Lazar Stojkovic, Lina Verbakel, Ainhoa Letamendia, Matteo Cornaglia, Laurent Mouchiroud

**Affiliations:** Nagi Bioscience SA, EPFL Innovation Park, 1025 Saint-Sulpice, Switzerland; Bayer S.A.S., Bayer CropScience France, Sophia Antipolis CS90153 Valbonne, France

**Keywords:** developmental and reproductive toxicity (DART), New Approach Methodologies (NAMs), *Caenorhabditis elegans*, whole-organism phenomics, high-content screening, microfluidics, NOAEL, agrochemicals

## Abstract

Vertebrate developmental and reproductive toxicity (DART) testing is costly and slow, and it is difficult to scale for large chemical libraries. In contrast, in vitro assays are higher throughput but often provide non-integrative readouts that do not reflect whole-organism physiology. New Approach Methodologies (NAMs) aim to bridge this gap by using non-mammalian in vivo models that retain physiological complexity while improving scalability. Here we present SydLab™ One, a fully automated and integrated platform that enables high-content *Caenorhabditis elegans* phenomics for DART screening. The system supports standardized culture and continuous monitoring of growth, reproduction, and progeny development, allowing direct comparison across compounds and experiments. After establishing robust baseline dynamics under control conditions, we validated assay resolution with two reference compounds and showed that the approach distinguishes maternal toxicity from direct embryo- or progeny-specific effects. We then performed a blinded screen of 21 benchmark compounds with known vertebrate outcomes and an applied screen of 45 compounds, primarily agrochemicals. The assay achieved balanced accuracies of 84% and 78%, respectively, supporting SydLab™ One as a practical NAM for early-stage DART hazard identification and compound prioritization ahead of resource-intensive vertebrate studies.

## INTRODUCTION

The increasing production of chemicals by industrial, agricultural, and pharmaceutical sectors raises significant concerns about their potential impact on human health and environmental biodiversity. Rigorous toxicity assessment is essential prior to their widespread use. However, traditional mammalian *in vivo* studies for developmental and reproductive toxicity (DART) are mainly performed using mammalian *in vivo* models such as rat and rabbit. However, these studies are costly, time-consuming such that they are poorly suited to large-scale screening, and raise ethical concerns [1]. In contrast, *in vitro* cellular assays offer higher throughput but provide partial and often non-integrative readouts that cannot recapitulate whole-organism physiology. To fill this gap, New Approach Methodologies (NAMs) increasingly integrate non-mammalian *in vivo* models that retain physiological complexity while reducing vertebrate use. In this context, the nematode *Caenorhabditis elegans* (*C. elegans*) has emerged as a powerful model for DART[2].

*C. elegans* is well-suited for high-throughput and high-content toxicology screening due to its small size, short life cycle (∼3 days from egg to adult), high reproductive rate and lack of ethical constraints. Its genetic and physiological conservation with higher organisms, such as pathways involved in xenobiotic metabolism, makes it a valuable model for predicting toxicity in humans and other animals[3–10]. Regulatory agencies have recognized its relevance for ISO standards for water quality assessment, and the model has been extensively used in ecotoxicology and neurotoxicity research[6,7,9,11–15].

Among toxicological endpoints, DART is critical for the pharmaceutical and agrochemical product development pipelines. In regulatory mammalian testing, DART encompasses both prenatal developmental toxicity studies and multigenerational fertility assessments. Early identification of such effects is essential to avoid investments in candidates that may fail at late stages of development. *C. elegans*-based DART assays have shown high concordance with mammalian outcomes by measuring adverse effects on development, fertility and progeny fitness[8,10,16–18]. However, these assays typically rely on manual, endpoint-based measurements that do not readily distinguish maternal toxicity from direct effects on embryos or progeny within a single experimental workflow. Existing semi-automated approaches, such as multi-well imaging systems[19–25] or flow cytometry[8,16,26–28], offer partial solutions but still face challenges such as labor-intensive handling, limited number of phenotypic endpoints, and low temporal resolution. These limitations constrain standardization and throughput, and they restrict comprehensive toxicokinetic analysis, mechanistic assessment, and longitudinal monitoring.

In recent years, microfluidic platforms have emerged as a promising solution for *C. elegans* toxicology testing, enabling integration with automated systems and promoting standardized assays through precise control of environmental conditions, reduced reagent usage, and improved throughput[29,30]. These platforms have evolved to support applications ranging from short-term toxicity testing to aging studies [31–34]. However, in many existing setups, worm immobilization remains a common approach for imaging which can introduce biases in developmental and reproductive measurements. Moreover, current platforms generally lack integrated machine learning (ML)-based object detection capable of segmenting and classifying worms across all developmental stages while extracting multi-phenotypic endpoints through hourly longitudinal imaging.

To address these limitations, Nagi Bioscience developed SydLab™ One, a fully integrated and automated platform designed to streamline *C. elegans*–based toxicological assays. SydLab™ One combines microfluidics, robotics, and ML-based analysis to automate worm handling, chemical exposure, hourly longitudinal imaging, and high-content data extraction from freely moving worms. The platform enables parallel testing of multiple conditions and multiparametric analysis across a range of DART endpoints. Together, these features allow comprehensive assessment of DART toxicity for multiple compounds within a single experiment. Continuous, non-invasive observation and high-content data generation unlock detailed phenotypic characterization notably disentangling maternal toxicity from primary embryotoxic or progeny-specific effects, thereby supporting robust compound classification at early stages of candidate development.

To validate the predictive performance of the SydLab™ One DART assay, we implemented a stepwise evaluation approach. After establishing robust developmental and reproductive dynamics under control conditions, we demonstrated assay resolution using two reference compounds with distinct toxicity profiles. We then conducted a blind screen of 21 benchmark compounds with known mammalian DART outcomes, followed by an applied screening of 45 compounds focused mainly on agrochemicals. The latter was designed to assess scalability, consistency across experimental repeats, concordance with internal rat developmental toxicity data, and the ability of the platform to resolve structure-activity relationships through the analysis of compound derivatives.

## RESULTS

### Whole-organism developmental and reproductive dynamics in control conditions

We developed SydLab™ One, a fully automated robotic platform designed to standardize *C. elegans* experimentation. The system integrates controlled microfluidic culture, precise temperature regulation (20-33 °C), and hourly longitudinal brightfield imaging (Figure 1A). Each experiment uses four chips, each containing 16 independent channels, enabling testing of up to 64 conditions in parallel (Figures 1B and 1C). Within each channel, worms are distributed in eight chambers in small groups (1-4 worms), preserving single-worm resolution while allowing the observation of approximately 1,000 animals per run. Controlled microfluidic flow ensures regular and precise delivery of food and compounds at defined time points. Images of the four chips are captured every hour and are processed by ML algorithms developed in-house to segment worms and extract developmental and reproductive features in real time, thereby generating high-content datasets (Figure 1D-1E). To establish the baseline of *C. elegans* development and reproductive rate on-chip under SydLab™ One control, synchronized L1 larvae were monitored under control conditions (1% water and 1% DMSO). Hourly imaging across 100 h (∼4 days) provides continuous readouts of growth, fertility and progeny emergence (Figures 1D-1F and Figures S1A-S1B). Worm growth within the platform followed the expected sigmoidal trajectory previously described for *C. elegans*, reaching a median adult length of approximately 1300 µm (K_length_ CV: ±3.8%) and a maximum area of ∼83 000 µm^2^ (K_area_ CV: ± 4.2%) (Figure 1F) [35]. The time to reach half of the maximal size (r_length_ ≈ 49h; r_area_ ≈ 60 h) reflected normal developmental kinetics at 20 °C (Figure 1F).

**Figure 1.**
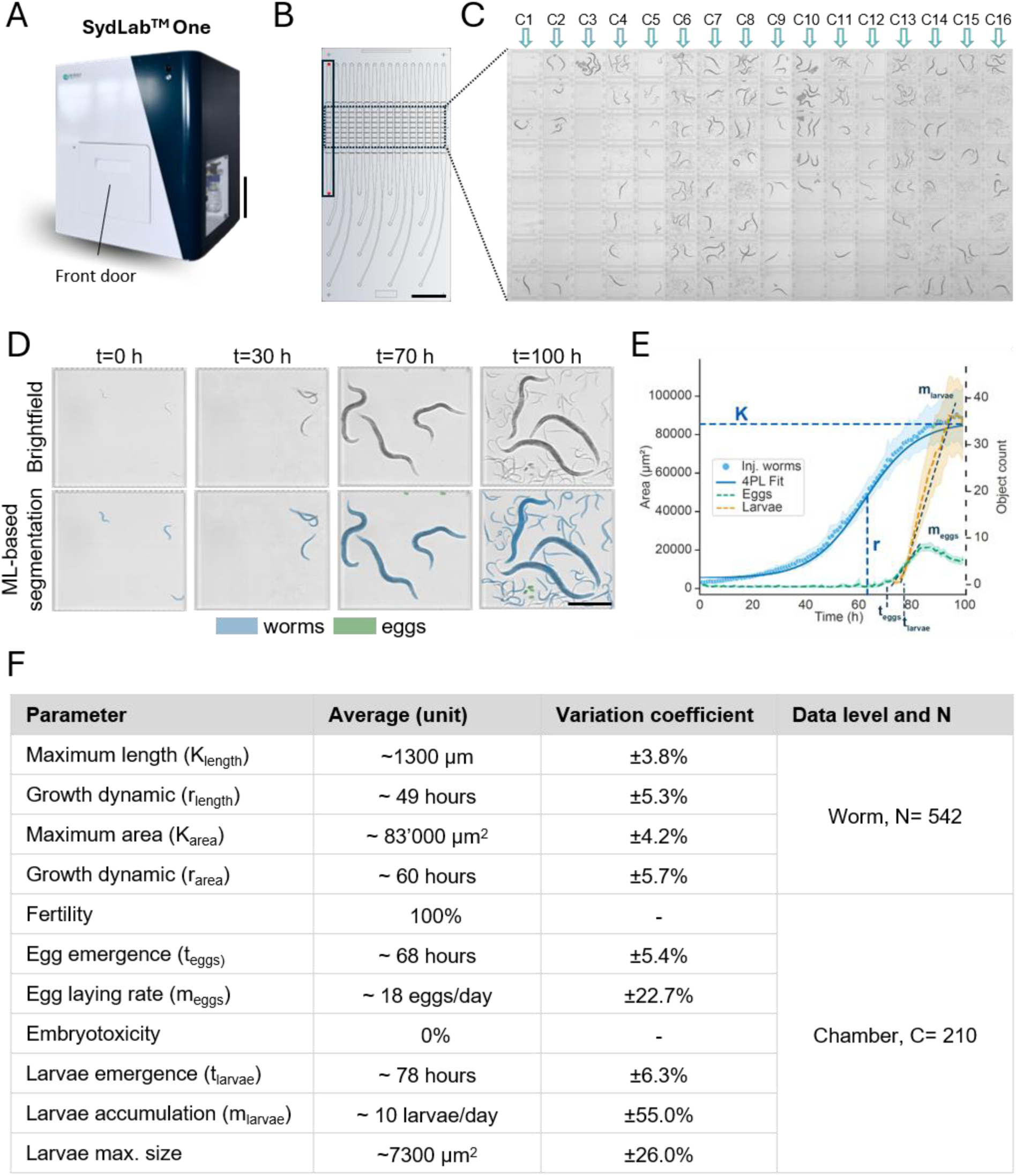
SydLab™ One automated platform for toxicity testing with multi-endpoints extraction and hourly longitudinal imaging. A) SydLab™ One bench-top platform (∼66 × 60 × 71 cm, width × depth × height; approximately 100 kg) integrates the components required for automated C. elegans toxicity testing. The front door opens to a temperature-controlled compartment that houses up to four microfluidic chips mounted in custom chip holders connected to the fluidic network. The integrated microfluidic network controls fluidic flows for standardized delivery of worms, food, and compounds inside the chips. The integrated microscope is mounted on a computer-controlled 3-axis positioning system, enabling automated sequential imaging of predefined chamber positions. Scale bar, 20 cm. B) Microfluidic chip schematic with 16 independent channels. The black rectangle highlights one channel. Each channel is connected to one inlet and one outlet (red dots) and contains eight experimental chambers used for image acquisition and data extraction (black dotted rectangle). Channel path lengths differ to accommodate inlet/outlet positioning and chip-holder constraints. Scale bar, 1 cm. C) Brightfield overview of all chambers within one chip at the end of an L1 experiment with compound treatments. D) Representative images of control worms extracted from hourly longitudinal imaging, together with segmentation masks generated by ML-based object detection distinguishing between worms and eggs. E) N2 worm growth and progeny production in control condition at 20°C. Mean worm length (blue circles) with SD (shaded area) was fitted using 4-parameter logistic regression (blue line). Maximum length (Klength) represents worm size at the maximum asymptote, while growth dynamic (rlength) is the time at which half of Klength is reached. Egg (green dotted line) and larvae (yellow dotted line) counts were averaged at the chamber level and normalized to the number of worms. The 95% CI is displayed as shaded area. Egg laying rate (meggs) and larvae accumulation (mlarvae) were derived from the slope of linear regression fits (dotted black lines). F) Summary table of endpoints for control worm development and reproduction analysis extracted with SydLab™ One. In addition to the endpoints described in E, worm size is also monitored by extracting worm area from the detection mask, allowing calculation of maximum area (Karea) and growth dynamic (rarea) as well as fertility, which is the percentage of chambers where eggs were detected, and embryotoxicity, the percentage of chambers without larvae among those that had eggs at earlier time points.

Sexual maturity was reached at approximately 68 h (teggs ≈ 68 hours ± 5.4 % CV), coinciding with first egg detection. Across all chambers, adult worms were fertile, confirming optimal culture and feeding conditions (Figure S1B). The mean egg-laying rate, calculated from linear regression of egg counts during the first 12 h after teggs, was ∼18 eggs/worm per day (teggs CV: ±22.7 %). This apparent underestimation compared with manual plate-based assays likely reflects biological asynchrony in the onset of egg laying and early hatching events within the 12-h window, which remove eggs from the detectable pool. Although cumulative egg counts were not computed over the full reproductive span, this short-term metric provided a robust and internally consistent indicator of progeny production dynamics for comparative analysis.

Larvae emergence occurred ∼10 h after the first egg detection (t_larvae_ ≈ 78 h ± 6.3 % CV), consistent with the duration of *C. elegans* embryogenesis[35]. Embryotoxicity was absent under control conditions as all chambers in which eggs were detected later displayed larvae. Larval accumulation rates, derived from the slope of larvae counts over time, averaged ∼10 larvae per day (±55 % CV). The maximum larval area reached ∼7300 µm² (±26 % CV). Despite higher variability in larval-related features, partly due to larvae moving within the channels and clustering in certain chambers, sometimes escaping accurate counting, the parameters were reproducible across replicate experiments (Figure S1A–B).

These control measurements establish a reference baseline for growth, fertility, and progeny development on SydLab™ One, enabling quantitative comparison of compound-induced deviations across experiments. Importantly, growth, sexual maturation, egg production, and progeny emergence in the microfluidic chips were consistent with expected *C. elegans* developmental and reproductive dynamics at 20 °C, supporting the suitability of the chip environment for longitudinal DART phenotyping.

### Developmental and reproductive toxicity of reference compounds

To evaluate the on-chip *C. elegans* DART assay’s ability to resolve compound-specific DART profiles, we first tested two well-characterized compounds: 5-fluorouracil (5-FU), a cytostatic antimetabolite that inhibits thymidylate synthase and interferes with DNA synthesis[36,37], and benzalkonium chloride (BAC), a cationic surfactant widely used as an antimicrobial agent known for its reproductive and developmental effects[38]. These chemicals were selected for their distinct mechanisms of action and well-established mammalian DART profiles, enabling cross-species comparison.

L1-synchronized larvae were loaded into chips, cultured for 48 h under control conditions to reach the late L4 stage, immediately before sexual maturity, to ensure proper developmental progression (Figure 2A). Subsequently, we chronically exposed *C. elegans* to five compound concentrations with a relative range comparable to cell-based assays and vertebrate testing for ∼55 hours (∼2 days).

**Figure 2.**
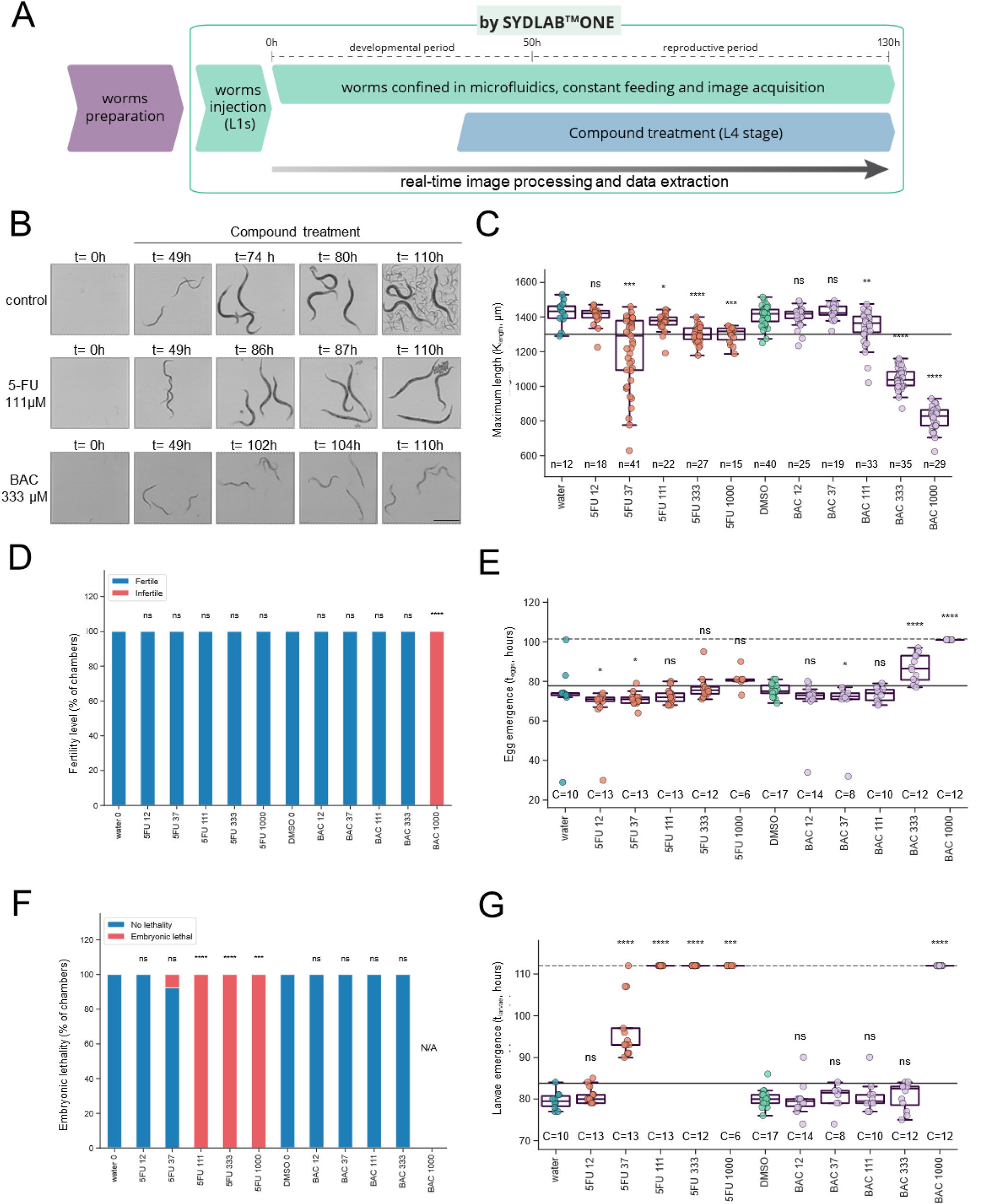
Validation of the DART assay with two well-known compounds. A) Experimental pipeline of the DART assay with SydLab™ One. Worms’ maintenance and synchronization are performed outside the device following optimized protocols (see Materials and Methods). L1 larvae loading in the chips, feeding, compound treatment, image acquisition and extraction of endpoints are executed by the platform during 5 days. B) Brightfield images of worms’ developmental and reproductive state upon treatment with 5-fluorouracil (5-FU) or Benzalkonium chloride (BAC) compared to control at indicated timepoints. Scale bar, 500 µm. C) Maximum length (Klength) under 5-FU or BAC treatment compared to their respective control (water for 5-FU and DMSO for BAC). Datapoints correspond to the Klength for individual worms. Statistical testing using Mann-Whitney U tests. D) Worm fertility per condition calculated at chamber level and shown as the frequency of chambers containing eggs. Chi-Square test performed. E) Timing of egg emergence in chambers reflecting the timing of sexual maturity. Dashed horizontal line marks the last time point of the experiment. Datapoints on this line mean that no eggs were detected throughout the experiment. Mann-Whitney U tests performed. F) Embryotoxicity per condition defined as the percentage of chambers with larvae among those that contained eggs. Chi-Square tests between treatments and respective controls. G) Timing of larvae emergence (tlarvae) per chamber per condition. Mann-Whitney U tests performed. Dashed horizontal line marks the last time point of the experiment. Datapoints on this line indicate that no larvae were detected in these chambers throughout the experiment. The solid horizontal lines in panels D and E illustrate the endpoint-specific threshold used to call adverse effects (see Materials and Methods). For all boxplots in this study, the middle line corresponds to the median, the box includes 50% of values (IQR), and the whiskers show the range of values within 1.5×IQR. The number of worms or chambers analyzed are indicated as n= or C= respectively on the graphs.

5-FU exposure induced a mild, concentration-dependent inhibition of maternal development that was detectable from 37 µM onward. Growth-curve analysis revealed a modest reduction in both maximum worm size and developmental progression (Figures 2B-C and S2A-C), as expected from 5-FU’s cytostatic mode of action. Fertility was not impacted as all chambers containing worms displayed eggs across all doses (Figure 2D). Egg-laying onset showed only minor delays, consistent with the observed shift in developmental timing (Figure 2E). The dominant effect of 5-FU at concentrations ≥37 µM was embryonic lethality: eggs failed to hatch, resulting in a complete absence of progeny (Figure 2F-G and S2E-F). These findings reflect a strong embryotoxic phenotype, mirroring previously reported adverse effects in both *C. elegans* and mammalian models[36,37].

BAC exposure resulted in a distinct toxicity profile compared with 5-FU. Impairment of maternal development was evident starting at 111 µM and became more pronounced at higher concentrations. Worms showed a clear dose-dependent reduction in maximum size and growth rate, culminating in complete developmental arrest at the highest concentration (Figures 2C and S2A-C). Consequently, egg production was delayed, with no progeny produced when worms failed to reach sexual maturity at the highest dose (Figures 2B, 2D-G and S2D-F). Thus, BAC primarily disrupts maternal physiology, and the reduced reproductive outputs arise largely as a downstream consequence.

Comparing 5-FU and BAC demonstrates the ability of the multi-endpoint *C. elegans* assay to distinguish between primary embryotoxicity and secondary reproductive failure driven by maternal toxicity. Continuous monitoring on the SydLab™ One platform confirmed distinct toxicity patterns and allowed attribution of adverse outcomes to their origin within a single experimental setup.

Together, these results show that this whole-organism approach generates interpretable phenotypic profiles and provides a foundation for multi-compound screening in *C. elegans*.

### Screening of 21 Benchmark Compounds

To evaluate the predictive performance of the DART assay, we conducted a blind screening of 21 benchmark compounds, with well-characterized vertebrate DART profiles, spanning diverse pharmacological and toxicological classes (Table 1). Each compound was tested in triplicate at five concentrations (12-1000 µM) in two independent experiments. Endpoints describing growth, reproduction, and progeny development were normalized to their respective solvent controls and expressed as fold changes. Adverse effects were called when fold changes significantly exceeded endpoint-specific thresholds defined from control variability (Table 3).

**Table 1.** List of 21 Benchmark Compounds for Blind Testing in DART Validation.

| **Type** | **Name** | **Provider** | **Reference** | **CAS No.** | **Molecular weight (g/mol)** | **Solvent** | **# exp** |
|---|---|---|---|---|---|---|---|
| Central metabolite inhibitor | 5-Fluorouracil | Sigma-Aldrich | F6627 | 51-21-8 | 130.08 | water | 2 |
| Vitamin | Ascorbic acid (L-) | Sigma-Aldrich | A5960 | 50-81-7 | 176.12 | water | 2 |
| Antimicrobial agent | Benzalkonium chloride | Sigma-Aldrich | B6295 | 63449-41-2 | 360 | DMSO | 2 |
| Chemical agent | Bisphenol A | Sigma-Aldrich | 239658 | 80-05-7 | 228.29 | DMSO | 2 |
| DNA Modifier | Busulfan | Sigma-Aldrich | B2635 | 55-98-1 | 246.30 | DMSO | 4 |
| Glucocorticoïde hormone | Dexamethasone | Sigma-Aldrich | D4902 | 50-02-2 | 392.46 | DMSO | 3 |
| Antihistamine | Diphenhydramine hypochloride | Sigma-Aldrich | D3630 | 147-24-0 | 291.82 | water | 2 |
| Receptor modulator | Fingolimod hypochloride | Sigma-Aldrich | Y0002055 | 162359-56-0 | 343.93 | water | 2 |
| DNA synthesis inhibitor | Hydroxyurea | Sigma-Aldrich | H8627 | 127-07-1 | 76.05 | water | 4 |
| Kinase modulator | Imatinib | Sigma-Aldrich | CDS022173 | 152459-95-5 | 493.60 | water | 3 |
| metal chloride salt | Lithium chloride | Sigma-Aldrich | L9650 | 7447-41-8 | 42.39 | water | 4 |
| Central metabolite inhibitor | Methotrexate hydrate | Sigma-Aldrich | M9929 | 133073-73-1 | 454.44 (anhydrous basis) | DMSO | 4 |
| Endogenous metabolite | Methoxyacetic acid | Sigma-Aldrich | 194557 | 625-45-6 | 90.08 | water | 2 |
| Pesticide | Paraquat (Methyl viologen dichloride hydrate) | Sigma-Aldrich | 856177 | 75365-73-0 | 257.16 (anhydrous basis) | DMSO | 1 |
| Antibiotic | Penicillin G sodium salt | Sigma-Aldrich | P3032 | 69-57-8 | 356.37 | water | 3 |
| Channel modulator | Phenytoin (5,5-Diphenylhydantoin) | Sigma-Aldrich | D4007 | 57-41-0 | 252.27 | DMSO | 4 |
| Steroïd hormone | Progesterone | Sigma-Aldrich | P8783 | 57-83-0 | 314.46 | DMSO | 2 |
| Ionic compound | Sodium chloride | Sigma-Aldrich | 221465 | 1310-73-2 | 40.00 | water | 2 |
| Antibiotic | Tetracycline hydrochloride | Sigma-Aldrich | T7660 | 64-75-5 | 480.90 | water | 2 |
| Human teratogen | Thalidomide | Sigma-Aldrich | T144 | 50-35-1 | 258.23 | DMSO | 3 |
| Enzyme modulator | Thiamazole | Sigma-Aldrich | Y0000336 | 60-56-0 | 114.17 | water | 2 |

The composite heatmap (Figure 3A) summarizes the No Observed Adverse Effect Level (NOAEL) for each compound across all developmental and reproductive endpoints, defined as the highest tested concentration at which no significant adverse effect was detected.

**Figure 3.**
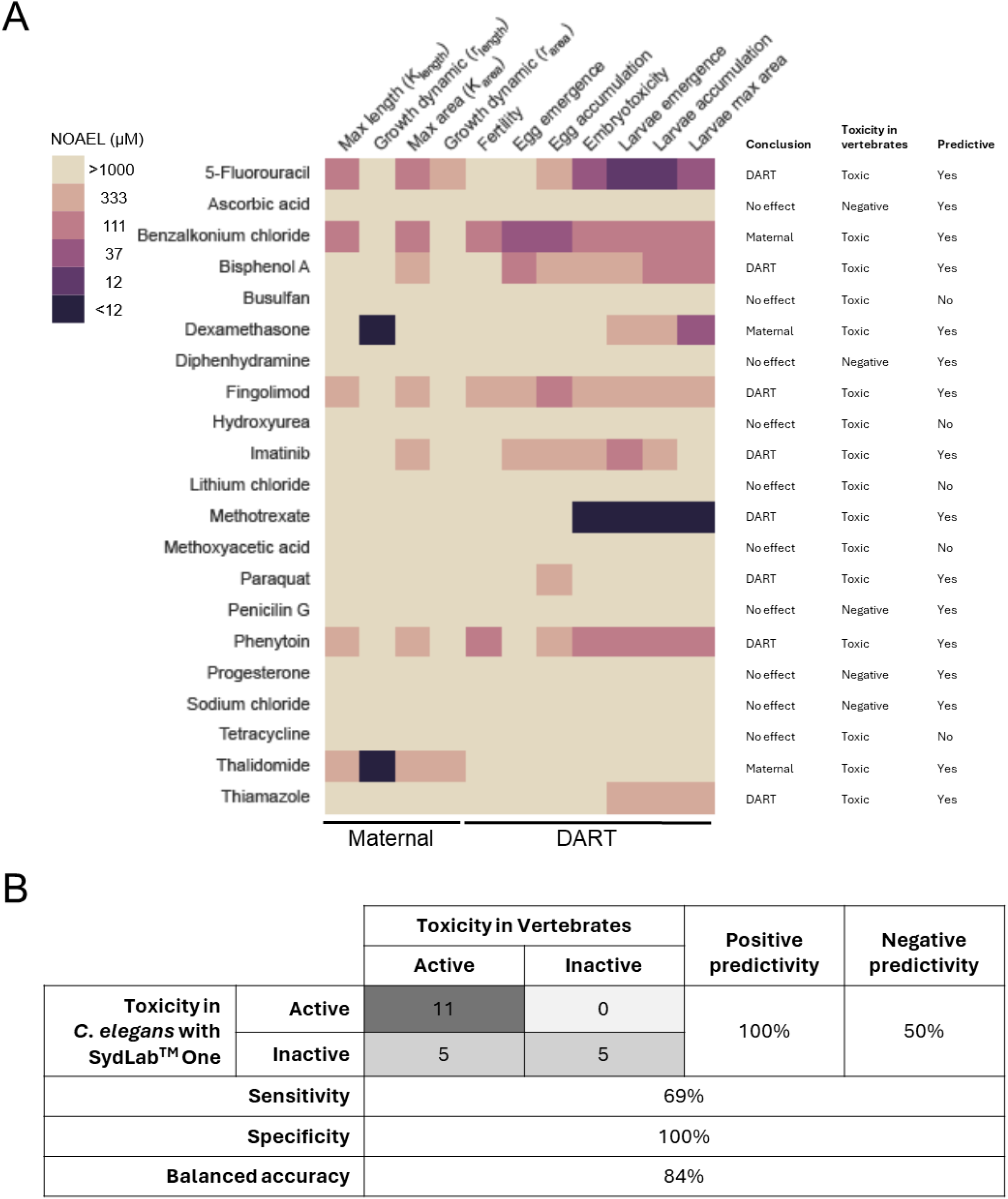
Blind testing of 21 benchmark compounds. (A) Heatmap showing NOAELs for each parameter, indicated with scaled colors. For each compound, five concentrations (1000 µM, 333 µM, 111 µM, 37 µM, and 12 µM) were tested. Significant adverse effect defined after Mann Whitney U test was evaluated as fold change relative to the control, above endpoints-specific thresholds established according to control variability. Data from at least 2 experiments (except for Paraquat, 1 experiment) and on average 523 worms observed per compound. B) Comparative table summarizing toxicity profiles in *C. elegans* extracted using SydLab™ One and in vertebrates according to the AlterTox report, combining multiple toxicity databases. Positive predictivity refers to the proportion of compounds identified as toxic in *C. elegans* that also exhibit toxicity in vertebrates. Negative predictivity represents the percentage of compounds that are not toxic in *C. elegans* and are also found to be non-toxic in vertebrates. Sensitivity reflects the fraction of toxic compounds in vertebrates that the *C. elegans* assay correctly detects as toxic. Specificity is the percentage of compounds that are non-toxic in vertebrates and are correctly classified as non-toxic by the *C. elegans* assay. Balanced accuracy is calculated as the average of sensitivity and specificity.

All compounds reported as non-toxic in vertebrate studies (sodium chloride, ascorbic acid, progesterone, diphenhydramine and penicillin G) were also classified as non-toxic in *C. elegans*, showing the absence of false positives (specificity = 100%). Among the 16 vertebrate toxicants, 11 were detected as toxic in *C. elegans*, yielding a sensitivity of 69%, while five did not elicit detectable adverse effects under the tested conditions. For example, in contrast with findings in rodent models[39–41], hydroxyurea, lithium chloride and methoxyacetic acid appeared non-toxic in our assay. These discrepancies may reflect differences in exposure timing, insufficient effective concentrations or specific conditions not represented in our setup (see Discussion). Within the true-positive group, distinct toxicity profiles were resolved. Methotrexate showed the strongest embryotoxicity, with effects detected at the lowest concentration tested (NOAEL = 12 µM). In contrast, thalidomide and dexamethasone primarily induced maternal toxicity at comparable doses, illustrating the ability of the assay to distinguish DART-specific effects from secondary reproductive impairment driven by maternal toxicity.

Overall, the assay correctly classified 16 of 21 compounds tested. With a specificity of 100% and a sensitivity of 69%, the assay achieved a balanced accuracy of 84% (Figure 3B). Together, these results demonstrate good concordance between the SydLab™ One DART assay and vertebrate DART outcomes and support its utility for whole-organism developmental and reproductive toxicity screening within New Approach Methodologies.

### Agrochemical Toxicity Profiling

To evaluate the performance of the DART assay in an applied context, we tested a panel of 39 agrochemical and six additional non-agrochemical compounds (Table 2). Classification of the agrochemical compounds as toxic for DART was based primarily on definitive and preliminary rat developmental toxicity studies. An expert call was assigned to each compound according to a standardized evaluation framework that considered maternal toxicity and embryofetal toxicity (including post-implantation loss, fetal observations, and fetal body weight). Each compound was tested at five concentrations (12-1000 µM) with an average of 275 worms per compound across technical replicates and two independent experiments; 13-cis retinoic acid, Acaricide derivative 1 and Carbamate herbicide derivative 2 were tested in a single experiment. Adverse effects were identified when fold changes exceeded parameter-specific thresholds relative to the internal control (see Materials and Methods and Table 3).

**Table 2.** List of Agrochemical and non-Agrochemical Compounds Used in the DART Case Study.

| **Type** | **Name** | **CAS No.** | **Molecular weight (g/mol)** | **Solvent** | **# exp** |
|---|---|---|---|---|---|
| Agrochemicals | Acaricide derivative 1 | ND | 390.3 | DMSO | 1 |
|  | Chloroacetanilide derivative 1 | ND | 269.8 | DMSO |  |
|  | Sulfonylurea derivative 1 | ND | 369.37 | DMSO | 2 |
|  | Arylimine derivative 1 | ND | 346.5 | DMSO | 2 |
|  | Arylimine derivative 2 | ND | 282.4 | DMSO | 3 |
|  | Arylisoxazoline derivative 1 | ND | 525.8 | DMSO | 2 |
|  | Arylsulfoxide derivative 1 | ND | 387.1 | DMSO | 2 |
|  | Azacarbinole derivative 1 | ND | 427.8 | DMSO | 2 |
|  | Nitrile herbicide derivative 1 | ND | 276.9 | DMSO | 3 |
|  | Benzimidazole derivative 1 | ND | 191.2 | DMSO | 2 |
|  | CR derivative 1 | ND | 363.3 | DMSO | 2 |
|  | CW derivative 1 | ND | 439.8 | DMSO | 3 |
|  | CY derivative 1 | ND | 589.7 | DMSO | 3 |
|  | Anilide derivative 1 | ND | 274.1 | DMSO | 2 |
|  | Safener derivative 1 | ND | 374.41 | DMSO | 2 |
|  | Carbamate herbicide derivative 1 | ND | 300.3 | DMSO | 2 |
|  | Dithiin, Multisite derivative 1 | ND | 282.3 | DMSO | 2 |
|  | Imidazolinone/Strobilurin derivative 1 | ND | 311.4 | DMSO | 3 |
|  | Hydroxyanilide derivative 1 | ND | 302.2 | DMSO | 2 |
|  | HPPD inhibitor derivative 1 | ND | 329.8 | DMSO | 2 |
|  | I-APES derivative 1 | ND | 359.4 | DMSO | 2 |
|  | Neonicotinoid derivative 1 | ND | 255.66 | DMSO | 2 |
|  | Anthranilamide derivative 1 | ND | 136.15 | DMSO | 3 |
|  | Keto-enol derivative 1 | ND | 399.4 | DMSO | 2 |
|  | Keto-enol derivative 2 | ND | 379.9 | DMSO | 2 |
|  | Carbamate insecticide derivative 1 | ND | 225.31 | DMSO | 2 |
|  | SDHI derivative 1 | ND | 317.4 | DMSO | 3 |
|  | Carbamate herbicide derivative 2 | ND | 300.31 | DMSO | 1 |
|  | Triazolinone derivative 1 | ND | 420.37 | DMSO | 2 |
|  | Pyroline derivative 1 | ND | 115.13 | DMSO | 2 |
|  | Tetronic acid derivative 1 | ND | 411.32 | DMSO | 2 |
|  | Tetramic acid derivative 2 | ND | 373.44 | DMSO | 2 |
|  | Neonicotinoid derivative 2 | ND | 252.72 | DMSO | 2 |
|  | Thiazolamide derivative 1 | ND | 317.4 | DMSO | 2 |
|  | Thiazolamide derivative 2 | ND | 360.4 | DMSO | 2 |
|  | Thiazolamide derivative 3 | ND | 322.3 | DMSO | 3 |
|  | Dithiocarbamate derivative 1 | ND | 240.43 | DMSO | 2 |
|  | Triazole derivative 1 | ND | 295.76 | DMSO | 2 |
|  | Strobilurin derivative 1 | ND | 408.37 | DMSO | 2 |
| Non-Agrochemicals | Valproic Acid Sodium Salt (antiepileptic) | 1069-66-5 | 166.19 | DMSO | 2 |
|  | 1, 3-Dinitrobenzene (male reproductive toxicant) | 99-65-0 | 168.11 | DMSO | 2 |
|  | 13-cis Retinoic Acid (human teratogen) | 4759-48-2 | 300.44 | DMSO | 1 |
|  | Benzylcetyldimethyl-ammonium Chloride (cationic surfactant) | ND | 396.09 | DMSO | 3 |
|  | Glycine (amino acid) | 56-40-6 | 75.067 | DMSO | 2 |
|  | Sodium Chloride (inorganic salt) | 7647-14-5 | 58.44 | DMSO | 2 |

**Table 3.** CV-based thresholds for detection of significant adverse effects.

| Dataset/Features | K<sub>length</sub> | r<sub>length</sub> | K<sub>area</sub> | r<sub>area</sub> |
|---|---|---|---|---|
| Threshold | 1 - 1x CV | 1 + 1x CV | 1 - 1x CV | 1 + 1x CV |
| Benchmarks | <0.92 | >1.05 | <0.9 | >1.05 |
| Agrochemical | <0.9 | >1.15 | <0.9 | >1.1 |
|  | Fertility | Egg emergence | Egg accumulation |  |
| Threshold | 1 - 1x CV | 1 + 1x CV | 1 - 0.5 x CV |  |
| Benchmarks | <1 | >1.05 | <0.72 |  |
| Agrochemical | <1 | >1.1 | <0.6 |  |
|  | Embryo survival | Progeny emergence | Progeny accumulation | Progeny max area |
|  | 1x CV | 1x CV | 1 - 0.5 x CV | 1 - 1x CV |
| Benchmarks | <1 | >1.05 | <0.55 | <0.8 |
| Agrochemical | <1 | >1.1 | <0.55 | <0.75 |

The resulting heatmap (Figure 4A) summarizes concentration-dependent effects across maternal and DART-specific endpoints reported as NOAEL values. Of the 14 compounds reported as non-toxic in rats, 11 showed no effect in *C. elegans* (specificity = 79%, Figure 4B). Three compounds, Carbamate insecticide derivative 1, Imidazolinone/Strobilurin derivative 1, and Hydroxyanilide derivative 1, did produce maternal (Carbamate insecticide derivative 1) or DART-specific effects (Imidazolinone/Strobilurin derivative 1 and Hydroxyanilide derivative 1) in *C. elegans*. Among the 31 compounds known to be toxic in rats, our assay correctly identified 24 as toxic in *C. elegans*, yielding a sensitivity of 77% (Figure 4B). The remaining seven compounds (1, 3-Dinitrobenzene, 13-Cis Retinoic acid, Nitrile herbicide derivative 1, I-APES derivative I, Neonicotinoid derivative 1, Thiazolamide derivative 3 and valproic acid sodium salt) did not trigger adverse effects in *C. elegans*, despite being toxic in rats (see Discussion).

**Figure 4.**
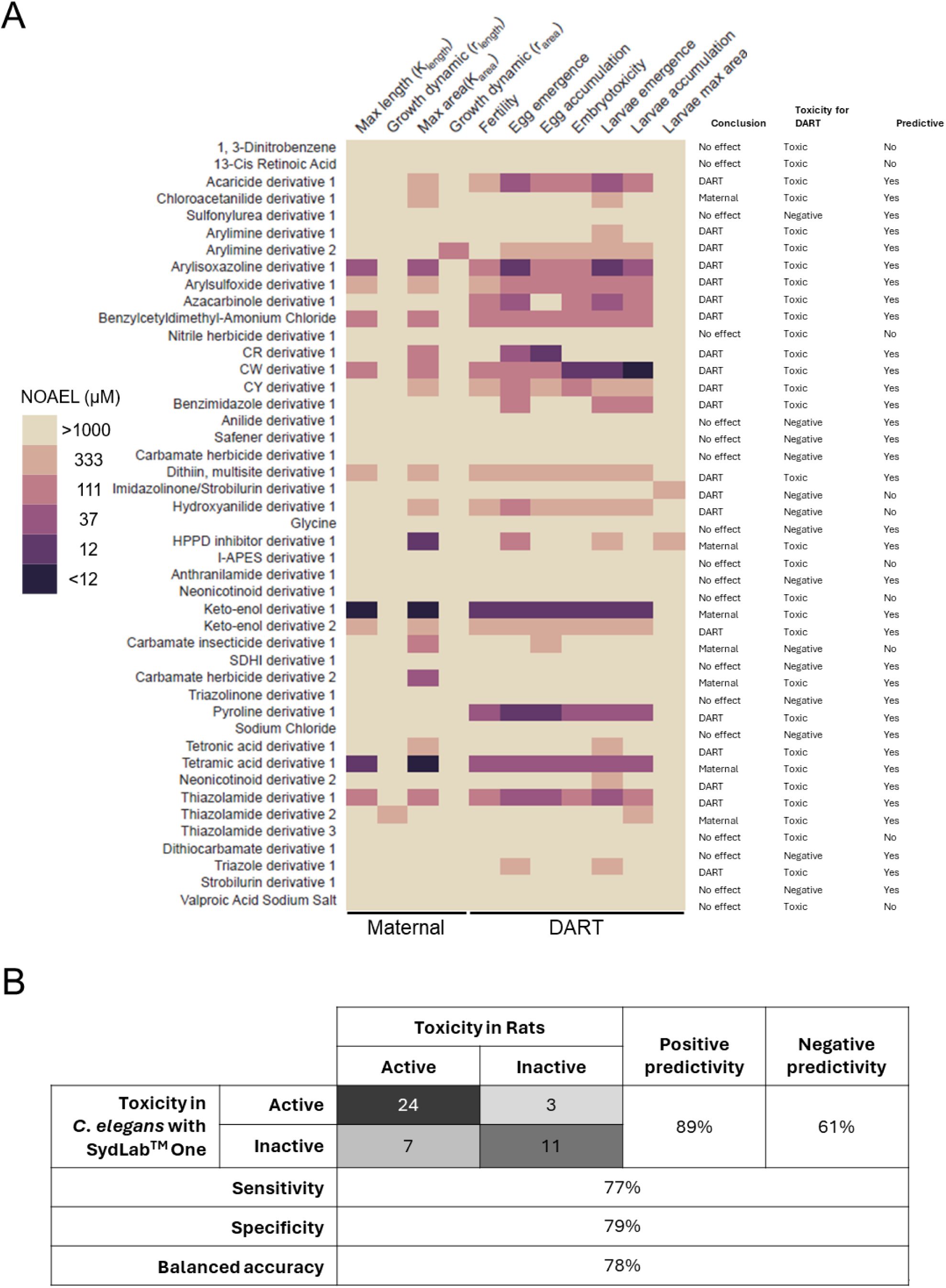
Case study: DART of agrochemicals. A) Heatmap showing NOAELs for each endpoint, indicated with scaled colors. For each compound, five concentrations (1000 µM, 333 µM, 111 µM, 37 µM, and 12 µM) were tested. Data from at least 2 experiments (except for 13-cis Retinoic Acid, Triazolinone derivative 1, Carbamate herbicide derivative 2, 1 experiment) and on average 275 worms tested for each compound. B) Comparative table summarizing agrochemical toxicity in *C. elegans* extracted using SydLab™ One and toxicity profiles in rats according to company testing.

The assay also distinguished between maternal toxicity and specific DART-related toxicity. For instance, Ketoenol derivative 1 and Tetramic acid derivative 2 induced strong maternal toxicity, while others like CW derivative 1 and Pyroline derivative 1 triggered DART-specific effects with NOAEL values in the lower concentration range and no or minimal maternal impact. Additionally, SydLab™ One’s DART assay revealed differences among derivatives of the same active substance: compounds within the thiamazolamide, keto-enol, and arylimine series showed distinct toxicity profiles. These observations highlight the system’s ability to resolve fine structure-activity relationships and support early prioritization of candidates with more favorable biological safety profiles.

Altogether, with a sensitivity of 77% and a specificity of 79%, the DART assay implemented on SydLab™ One achieved a balanced accuracy of 78% (Figure 4B), underscoring its value in early-stage chemical screening. Compared to time- and resource-intensive *in vivo* rat studies, our approach enables the detection of toxicants within one week using minimal resources. Notably, 77% of rat-identified toxicants were also detected in *C. elegans*, supporting early-stage hazard flagging before resource-intensive vertebrate testing. In addition, batch testing of compound derivatives can help prioritize formulations with more favorable safety profiles while retaining activity for crop protection or pest control.

## DISCUSSION

This study establishes SydLab™ One as a robust whole-organism phenomics platform for developmental and reproductive toxicity (DART) screening in *C. elegans*. By integrating standardized microfluidic culture, longitudinal imaging, and automated machine-learning-based extraction of growth, fertility, and progeny endpoints, the platform generates high-content, time-resolved phenotypic profiles spanning single-compound validation, blinded benchmark screening, and applied agrochemical testing. Across both screening series, the assay demonstrated good cross-species concordance, with balanced accuracies of 84% and 78%, respectively. A key advantage over traditional plate-based *C. elegans* assays is the ability to discriminate primary DART effects, such as embryotoxicity, from secondary reproductive impairment driven by maternal toxicity.

By resolving growth, fertility, embryo survival, and progeny dynamics over time, SydLab™ One DART assay consistently differentiated primary developmental toxicity from maternal-mediated reproductive impairment across reference compounds, benchmark chemicals, and agrochemical datasets. The contrasting profiles of 5-fluorouracil and benzalkonium chloride illustrate this capability: 5-fluorouracil induced a predominantly embryotoxic phenotype with limited maternal effects, whereas benzalkonium chloride primarily disrupted maternal growth and maturation, leading to downstream reproductive failure. When extended to larger compound sets, the platform not only classified compounds as toxic or non-toxic but also resolved distinct toxicity patterns affecting development, fertility, embryo survival, and progeny production. These readouts integrate responses at both the individual worm level (growth and maturation) and the population level (fertility, embryo viability, and progeny output), an integration that is difficult to achieve without longitudinal monitoring and supports the value of whole-organism phenotyping within New Approach Methodologies (NAMs).

The blind benchmark screen of 21 compounds demonstrated high specificity, with no false positives, and strong balanced accuracy, supporting assay reliability. False negatives were nevertheless observed, reflecting known biological and experimental limitations of the model. The five false-negative compounds in this panel were busulfan, hydroxyurea, lithium chloride, methoxyacetic acid, and tetracycline, corresponding to 11 true positives and 5 false negatives among the 16 vertebrate-positive benchmark compounds and therefore to the reported sensitivity of 69%. Some mammalian DART toxicants require higher effective concentrations to elicit phenotypes in *C. elegans*, as observed for hydroxyurea and lithium chloride, which typically induce effects above 1 mM[39,41]. For hydroxyurea and lithium chloride, the absence of detectable effects may therefore reflect insufficient effective internal exposure within the tested concentration range. For other benchmark false negatives, endpoint coverage and species-specific reproductive biology may also contribute. Busulfan is an alkylating agent widely used experimentally to deplete spermatogonial stem cells and disrupt spermatogenesis in rodents, with reported effects on germ-cell depletion, apoptosis, and DNA-damage signaling [42,43]. Methoxyacetic acid is teratogenic in rats [41] and is also recognized as an embryo- and testicular toxicant in experimental animals; proposed mechanisms include effects on developmental gene-expression programs and transport/metabolic context in fetal and Sertoli cells [44,45]. Other toxicities, such as those associated with tetracycline, depend on vertebrate-specific mechanisms including UVA/UVB-induced photosensitization and hepatotoxicity that are not represented in this system [46]. In addition, compound exposure was initiated at the L4 stage to prioritize reproductive and progeny endpoints. While this design improves reproducibility and interpretability, it may reduce sensitivity to compounds acting earlier in development. In the applied screen of 45 compounds, primarily agrochemicals, the assay achieved a balanced accuracy comparable to the benchmark screen and demonstrated utility for early ranking of compounds based on structure-activity relationships. Structurally related derivatives within the thiamazolamide, keto-enol, arylimine, and thiazolamide families displayed distinct phenotypic profiles, highlighting the platform’s ability to resolve fine differences within chemical series. This resolution supports the prioritization of candidates with more favorable biological safety profiles prior to vertebrate testing.

Discordant outcomes between *C. elegans* and rat data were informative rather than contradictory. Compounds reported as non-toxic in mammalian developmental studies but active in *C. elegans*, such as Carbamate insecticide derivative 1, likely reflect higher sensitivity of the nematode to biological perturbations relevant to invertebrates rather than mammalian DART liability. This interpretation is particularly relevant for agrochemical compounds, because *C. elegans* is a nematode and therefore belongs to Ecdysozoa, the same broad animal clade as arthropod pest species, whereas mammals are deuterostomes. Thus, for some pesticide modes of action, especially those targeting invertebrate neuromuscular or metabolic physiology, activity detected in *C. elegans* despite the absence of rat developmental toxicity may reflect genuine sensitivity of an ecdysozoan model rather than a false mammalian DART signal. Conversely, rat-toxic compounds inactive in *C. elegans* may reflect species differences in target biology or pathway conservation. For example, canonical vertebrate retinoic acid receptor signaling is not conserved in nematodes, which may contribute to the absence of detectable effects for 13-cis-retinoic acid in our assay [47].

Although compound-specific mechanistic confirmation was beyond the scope of this study, several plausible explanations can be proposed based on known target biology and endpoint coverage. In the applied screen, the seven false-negative compounds were 1,3-dinitrobenzene, 13-cis retinoic acid, Nitrile herbicide derivative 1, I-APES derivative 1, Neonicotinoid derivative 1, Thiazolamide derivative 3, and valproic acid sodium salt. These outcomes correspond to 24 true positives and 7 false negatives among the 31 rat-positive compounds, consistent with the reported sensitivity of 77%. Several of these discrepancies can be rationalized by endpoint mismatch. 1,3-Dinitrobenzene is primarily known as a male reproductive toxicant affecting testicular function in rats [48], whereas *C. elegans* lacks mammalian Sertoli cells and the present assay does not directly model male mammalian testicular architecture. Similarly, vertebrate developmental findings associated with bromoxynil-like nitrile herbicides include skeletal variations such as supernumerary ribs, which cannot be directly represented in a nematode model lacking vertebral and rib development. Valproic acid sodium salt provides another example of endpoint mismatch, as its mammalian teratogenicity is strongly associated with vertebrate neurulation and neural development[49], whereas *C. elegans* lacks a neural tube and placenta. For proprietary derivatives with limited publicly available mechanistic information, such as I-APES derivative 1 and Thiazolamide derivative 3, reduced internal exposure, exposure timing, or vertebrate-specific target biology may have contributed to the false-negative classification. For Neonicotinoid derivative 1, differences in receptor pharmacology, uptake, or detoxification between nematodes, target insects, and mammals may also influence assay sensitivity.

Conversely, the three false-positive outcomes in the applied screen were Carbamate insecticide derivative 1, Imidazolinone/Strobilurin derivative 1, and Hydroxyanilide derivative 1, corresponding to 11 true negatives and 3 false positives among the 14 rat-negative compounds and therefore to the reported specificity of 79%. These compounds may represent genuine nematode sensitivity rather than technical error. This interpretation is plausible for an insecticide-like carbamate derivative, as carbamates are acetylcholinesterase inhibitors and *C. elegans* acetylcholinesterases regulate cholinergic neurotransmission, with altered acetylcholine signaling affecting locomotion and egg-laying physiology [50]. It is also plausible for an imidazolinone/strobilurin-like derivative, since strobilurins inhibit mitochondrial respiration through the cytochrome bc1 complex, or complex III, a conserved bioenergetic target [51]. Finally, for a hydroxyanilide-like derivative, sterol- or lipid-associated biology may contribute to nematode sensitivity, as hydroxyanilide fungicides such as fenhexamid inhibit fungal sterol biosynthesis and lipid/sterol metabolism is important for *C. elegans* development and reproductive physiology [52,53]. Thus, these rat-discordant positive outcomes should not necessarily be interpreted as assay errors, but rather as potentially informative species-specific responses that can flag compounds for follow-up testing or mechanistic investigation.

Technical and biological factors may contribute to false negatives and represent opportunities for future optimization. Compound bioavailability may be reduced by adsorption into PDMS or chemical partitioning within the microfluidic system, more strongly affecting hydrophobic small molecules. Uptake is also influenced by the cuticle and xenobiotic transport and detoxification pathways, potentially limiting internal exposure despite application of high concentrations. In addition, exposure through food-containing medium mimics ingestion but does not capture other vertebrate-relevant routes such as inhalation or dermal exposure. These limitations could be partially addressed through alternative chip materials, surface treatments, direct assessment of internal exposure, or permeability-enhanced strains. Future work integrating internal concentration measurements, exposure modeling, and mechanistic follow-up assays would help distinguish true species-specific biology from limited bioavailability or exposure-window effects.

Overall, SydLab™ One provides a practical balance between throughput and biological integration, generating multi-endpoint DART profiles within approximately one week using limited compound material. While it does not replace vertebrate regulatory studies, it supports early hazard prioritization and more informed decision-making. Traditional in vitro cellular assays capture molecular or cellular effects but cannot recapitulate the integrated complexity of whole-organism development and reproduction, where interactions between tissues and physiological systems determine toxicity outcomes. In contrast, *C. elegans* offers a tractable system in which many developmental and metabolic pathways are conserved, enabling translation to higher organisms. Automated phenomics in *C. elegans* therefore represents a scalable NAM that complements in vitro approaches and supports more targeted vertebrate studies.

## MATERIALS AND METHODS

### SydLab™ One platform, chip design and fluidic operation

SydLab™ One is an automated microfluidic platform integrating chip handling, liquid reservoirs, programmable pumps and valves, temperature control, illumination, brightfield imaging, and computer-controlled actuation within a bench-top instrument. Experiments were performed using PDMS-on-glass microfluidic chips fabricated with a standard 10:1 PDMS base-to-curing-agent ratio. Each chip contains 16 independent channels, each connected to an individual inlet and outlet. Each channel contains a chamber array composed of pre- and post-chambers and eight experimental chambers used for imaging and quantitative data generation. The channels have different path lengths to accommodate the mechanical constraints imposed by inlet and outlet positioning. The chips are directly connected to inlet and outlet tubing through the chip holder. Chambers are separated by PDMS pillar-based filter structures that maintain worms within defined chambers while allowing controlled fluid exchange through the channel. The microfluidic chips are consumables designed for operation within the SydLab™ One platform and are not intended as standalone devices operated independently of the instrument. Chip fabrication followed a standardized soft-lithography workflow using 10:1 PDMS base and curing agent.

Before worm loading, chips are primed with buffer to fill the microfluidic network, pressurize the system, and remove potential bubbles. Synchronized L1 larvae were then introduced into the 16 independent microfluidic channels from channel-specific reservoirs using a predefined fluidic loading sequence. For each channel, a low-flow pull step draws larvae from the reservoir into the channel and promotes entry into the experimental chambers. A subsequent short adjustment step improves larval distribution across the chamber array. Finally, a gentle clearing step removes larvae remaining in the surrounding fluidic network outside the experimental chambers. The worm-loading reservoir tray is then replaced by reservoirs containing bacterial food medium with either vehicle control or test compound.

At the start of the feeding or treatment phase, an initial low-flow filling cycle is applied to exchange the priming buffer present in the channels with the corresponding bacteria preparation, with or without compound. Thereafter, hourly low-flow renewal cycles are applied to bring fresh preparation into each channel throughout the experiment. This feeding regime maintains continuous food availability and chronic compound exposure under standardized fluidic conditions.

The chips and liquid reservoirs are housed inside the temperature-controlled compartment of SydLab™ One. For the present experiments, the platform was operated at 20 °C. Temperature is controlled using thermoelectric assemblies. Once the target temperature is reached, temperature stability is maintained within ±0.5 °C. Because food and compound reservoirs are maintained within the same controlled environment as the chips, solutions are equilibrated to the operating temperature before and during delivery into the channels. During platform qualification, temperature was assessed across chip positions and remained within the expected variability of the temperature-control module, with no position-dependent gradient affecting the operating conditions. Fluid delivery and renewal were likewise verified across channels, and control experiments showed no systematic channel- or position-dependent differences across the biological endpoints measured in this study.

### Buffer preparation

S-medium was prepared from sterile S-Basal (100 mM NaCl, 5.8 mM K_2_HPO_4_, 44 mM KH_2_PO_4_ in deionized (DI) water) supplemented with 3 mM CaCl_2_, 3 mM MgSO_4_, 1 % (v/v) trace metals solution (5 mM Na_2_EDTA, 2.5 mM FeSO_4_ · 7 H_2_O, 1 mM MnCl_2_ · 4 H_2_O, 1 mM ZnSO_4_ · 7 H_2_O and 0.1 mM CuSO_4_ · 5 H_2_O in DI water), 10 mM C_6_H_5_K_3_O_7_ pH 6, 0.013 mM cholesterol, 0.135 mM ampicillin, 0.118 mM carbenicillin, 0.195 μM Doxycycline and 0.6 % (v/v) TWEEN® 20. S-medium was sterile-filtered through a 0.22 µm membrane before use.

### *C. elegans* synchronization at L1 stage

The N2 Bristol strain was provided by the Caenorhabditis Genetics Center (CGC). The worms were maintained at 20 °C on NGM plates seeded with *E. coli* OP50 according to standard protocols[54]. All experiments were conducted using the SydLab™ One microfluidic platform set at 20 °C starting with synchronized populations of L1 larvae.

To obtain synchronized L1 larvae, unsynchronized populations were washed using S-medium and filtered through a 30 μm filter (pluriStrainer®, SKU 43-50030). The retained adults were collected and incubated overnight in S-medium on a rotating shaker at 20 °C to allow egg hatching in solution. L1-arrested larvae were then selectively retrieved by filtration through a 10 μm filter (pluriStrainer®, SKU 43-50010). The concentration of L1 larvae was adjusted as defined for optimal L1 larvae loading and distribution in L1 chips by the SydLab™ One platform.

### Bacteria preparation

Freeze-dried E. coli OP50 were resuspended in S-medium to a final concentration of 109 cells/mL. This bacterial solution was filtered using superimposed 20 μm and 10 μm filters (pluriStrainer®, SKU 43-50020 and SKU 43-50010) to remove potential clumps. A fresh bacterial preparation was prepared after two days of experimentation to replace the current feeding reservoirs and add the compounds at the specified concentrations.

### Compounds preparation

Table 1 lists the 21 benchmark compounds used for blinded DART validation, while Table 2 lists the agrochemical and additional non-agrochemical compounds used in the applied case-study screen. The 21 benchmark compounds were selected a priori by AlterTox consulting using curated developmental and reproductive toxicity sources, including ReproTracker/Toxys, EMA, DB-ALM, ISO-related reference material, Society of Toxicology resources, EU-ToxRisk material, and PubMed literature. The panel included vertebrate DART-positive and DART-negative compounds to evaluate both sensitivity and specificity, and was designed to cover diverse chemical classes, biological activities, and toxicological mechanisms. When possible, priority was given to compounds represented in validation datasets for alternative developmental toxicity assays, including the embryonic stem cell test (EST), micromass test (MM), and whole embryo culture (WEC), while also considering compound availability, solubility, and compatibility with the assay concentration range.

For all compounds, a 100 mM stock solution was prepared in the appropriate solvent. Serial dilutions in resuspended freeze-dried OP50 were performed, adjusting the solvent concentration at 1% (v/v). Five different concentrations (12 μM, 37 μM, 111 μM, 333 μM and 1000 μM) were injected in the chips ∼50h after the experiment onset to start worm exposure at the fourth larval stage. Compound solubility at the highest concentrations was systematically verified. Regular mixing of the preparations and hourly injection in the chips ensured chronic exposure of the worms for ∼3 days. Negative controls were either 1% (v/v) water or 1% (v/v) DMSO, according to the solvent used to prepare compound stock solutions.

### SydLab™ One

Publicly available descriptions of the protected SydLab™ One apparatus and microfluidic chip are provided in EP4137558A1 and US11596945B2, respectively [55,56]. Operation of the SydLab™ One microfluidic network follows Nagi Bioscience SA standardized protocols. These protocols define the computer-controlled sequence of chip priming, larval loading and distribution, clearing of non-confined animals, initial channel filling, and hourly low-flow renewal of food and treatment solutions, as described above. The exact engineering set-points are platform-specific and are implemented automatically by the commercial instrument. Further proprietary implementation details beyond the public patent disclosures are not required for users to operate the platform or reproduce the biological workflow reported here.

### Image acquisition

Brightfield images were acquired every hour from each experimental chamber using the integrated custom microscope equipped with a CMOS 4MP monochromatic camera (2048 × 2048 px sensor; Basler), a fluor 10×/0.5 NA objective (Zeiss), and a custom LED illumination panel. The final optical magnification was 6×. Each acquired image corresponds to one experimental chamber rather than to one isolated animal. Images were acquired sequentially by moving the integrated microscope between predefined chamber positions using a computer-controlled 3-axis positioning system. The same chambers were repeatedly imaged throughout the experiment, providing hourly longitudinal imaging of worm growth, egg laying, embryo survival, and progeny development.

### Object detection and extracted endpoint definitions

Deep learning-based segmentation of objects was performed on brightfield images using a multi-class Mask R-CNN model trained to classify objects as worms or eggs. Within the worms category, initially injected worms were distinguished from subsequently produced progeny based on temporal and size information. The number of initially injected worms (N) was determined using the first 50 time points, a window that precedes progeny production. After this period, the N largest worms detected in each chamber were identified as initially injected worms, while additional smaller worms were classified as larvae/progeny. From the time of injection, worms were monitored for a period of 100 hours (∼4 days). The model is used for instance segmentation at the chamber-image level; the resulting masks provide object class, area, and shape information used for endpoint extraction. Code and supporting data availability are described in the Code Availability section.

Worm area and length were quantified from detection masks for each initially injected worm and used to build growth curves. Maximum size (K) and developmental speed (r), defined as the time to reach half of the maximum size, were estimated by fitting a four-parameter logistic regression to the growth curves.

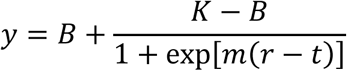

Where:

- *y* is the value of the modeled parameter, *e.g.,* area, length
- *t* is time
- *B* is the minimum asymptote, representing the initial worm size
- *K* is the maximum asymptote, representing the maximum worm size
- *r* is the inflection point, the time at ½ of K
- *m* is the slope at the inflection point

Eggs were detected as single eggs or clumps of eggs by the machine-learning algorithm. Sexual maturity (t_eggs_) was defined as the time at which the first egg(s) were detected in the chambers, and fertility as the proportion of chambers containing eggs among all chambers in which worms were detected per condition and calculated as follows:

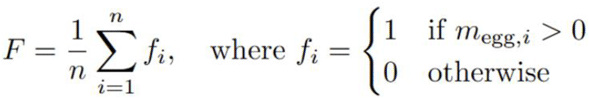

where *f_i_* is the fertility for a selected chamber.

At each time point, the number of eggs per worm was calculated by dividing the area of the detection mask(s) by the area of a single egg (1500 µm^2^ for the N2 strain) and normalizing it to the number of worms in the chamber.

Egg accumulation, representing the number of eggs laid per worm per day, was derived by fitting a linear regression on egg counts over a 12 h window starting at the time of egg emergence.

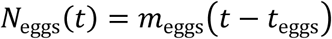

where N_eggs_ models the number of eggs at time t, *m_eggs_* is the slope of the fitted linear model indicating the rate of egg accumulation, *t_eggs_* is the time when the first egg appears.

Larvae emergence was defined as the time at which the first larvae were detected in each chamber. Larvae accumulation was calculated using a linear regression fit to larvae counts and represents the number of larvae appearing per day. Based on the larvae detection masks, larvae maximum area was extracted over the experimental period.

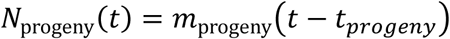

Embryo survival was defined as the proportion of chambers where larvae were detected among those that contained eggs, calculated as follows:

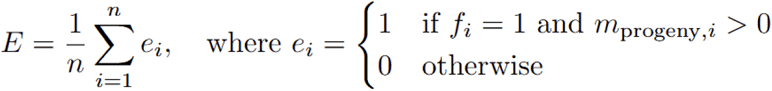

### Thresholding and NOAEL calculations

For each compound, the NOAEL (No Observed Adverse Effect Level) values were computed. Because the Benchmark and Agrochemical datasets exhibited different levels of variability, feature-specific thresholds were derived separately using the coefficient of variation (CV) of measurements from negative control. This ensures that adverse-effect detection is calibrated to the experimental noise specific to each group of experiments.

To quantify effects at each concentration tested, we computed the fold-change of each feature relative to the appropriate control (either water or DMSO; see Methods Tables 1 & 2) and assessed statistical significance using a Mann-Whitney U test. An effect was considered adverse when the *p*-value was < 0.05 and the fold-change exceeded the predefined thresholds (Table 3). A compound was classified as toxic when at least one endpoint showed an adverse effect at one or more concentrations in more than half of the experimental replicates (i.e., when the NOAEL was below the highest tested concentration for that endpoint).

Heatmap generation. The heatmaps presented in Figures 3 and 4 were generated using Python version 3.9 (https://www.python.org/), seaborn version 0.13.2 (https://seaborn.pydata.org/), and Matplotlib version 3.8.0 (https://matplotlib.org/). The resulting panels were assembled and formatted for publication using Affinity Publisher version 1.10.6 (https://affinity.serif.com/publisher/).

## ACKNOWLEDGEMENTS

The reference N2 Bristol strain was provided by the Caenorhabditis Genetics Center (CGC) funded by the National Institutes of Health - Office of Research Infrastructure Programs (P40 OD010440).

## AUTHORS CONTRIBUTION

EK and MB designed and conducted experiments. EK, MB, MP, AV and CJ analyzed data. MP and AV wrote the manuscript. LV, AL and LM revised the manuscript. MC and LM supervised the study.

## DATA AVAILABILITY

All data generated or analyzed during this study are included in this article and its Supplementary Information files.

## CODE AVAILABILITY

The code and supporting data files supporting the computational workflow used in this study are available in Zenodo at X (DOI: X).

## ADDITIONAL INFORMATION

Competing interests: This work was conducted in collaboration between Bayer CropScience France and Nagi Bioscience. MP, EK, MB, AV and LV are employees of Nagi Bioscience; CJ and AL are employees of Bayer CropScience France. MB and LS hold equity in Nagi Bioscience. MC and LM are co-founders of Nagi Bioscience and have a financial interest in the company.

