## Supplemental Figures for "WHOLE-ORGANISM PHENOMICS FOR DEVELOPMENTAL AND REPRODUCTIVE TOXICITY SCREENING"

### Figure S1

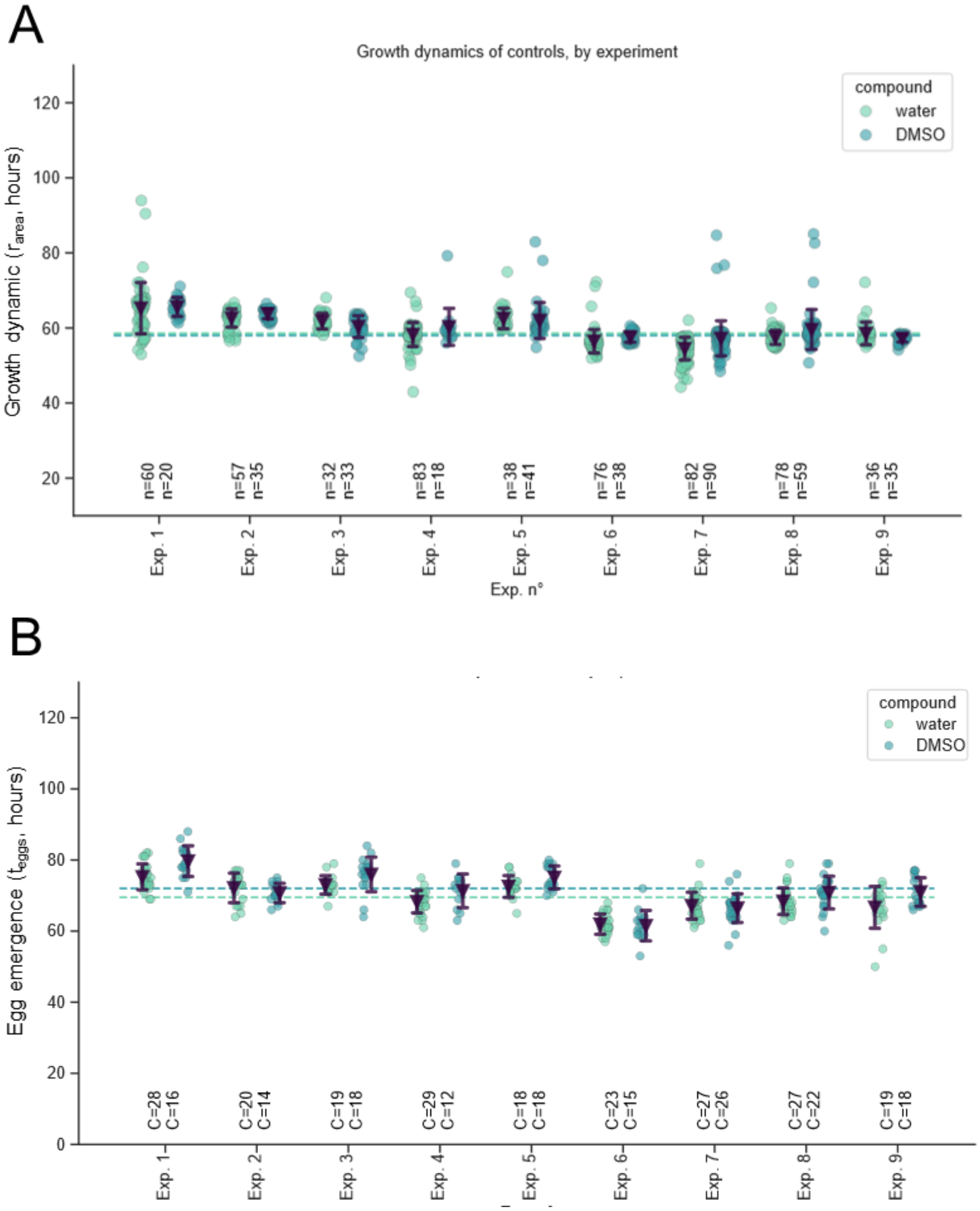


**Figure S1 - Reproducibility of representative extracted endpoints.**

A) Growth dynamic based on worm area measurements (rarea) from nine experiments for the two negative controls used in this study: 1% water (green) and 1% DMSO (blue). Individual datapoints for single worms, as well as mean and SD are shown (triangles and bars). The number of worms analyzed per experiment is indicated. Dashed horizontal lines show the mean values calculated for all experiments by condition. B) Timing of egg emergence (teggs), representative of the timing of worm sexual maturity from nine experiments for the two negative controls. Individual datapoints for individual chambers, along with the mean and SD (triangles and bars) are shown. Dashed horizontal lines show the mean values calculated from all experiments for either 1% water control or 1% DMSO control.

### Figure S2

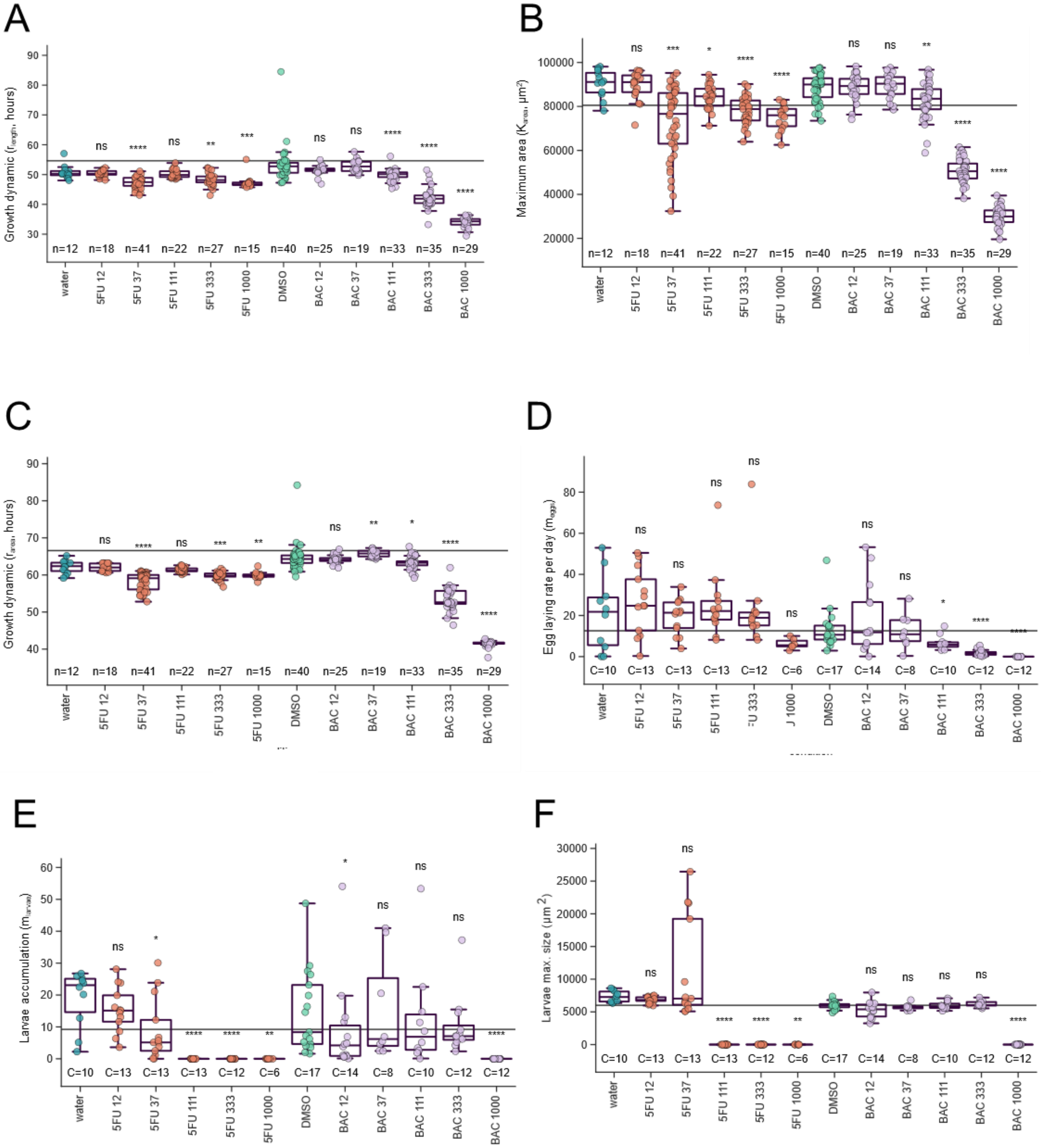


A
Growth dynamic ($r_{length}$, hours)
90
80
70
60
50
40
30
ns
****
ns
**
***
ns
ns
****
****
****
n=12 n=18 n=41 n=22 n=27 n=15 n=40 n=25 n=19 n=33 n=35 n=29
water
5FU 12
5FU 37
5FU 111
5FU 333
5FU 1000
DMSO
BAC 12
BAC 37
BAC 111
BAC 333
BAC 1000

B
Maximum area ($K_{area}$, $µm^2$)
100000
80000
60000
40000
20000
ns
***
*
****
****
ns
ns
**
****
****
n=12 n=18 n=41 n=22 n=27 n=15 n=40 n=25 n=19 n=33 n=35 n=29
water
5FU 12
5FU 37
5FU 111
5FU 333
5FU 1000
DMSO
BAC 12
BAC 37
BAC 111
BAC 333
BAC 1000

C
Growth dynamic ($r_{area}$, hours)
90
80
70
60
50
40
ns
****
ns
***
**
ns
**
*
****
****
n=12 n=18 n=41 n=22 n=27 n=15 n=40 n=25 n=19 n=33 n=35 n=29
water
5FU 12
5FU 37
5FU 111
5FU 333
5FU 1000
DMSO
BAC 12
BAC 37
BAC 111
BAC 333
BAC 1000

D
Egg laying rate per day ($m_{eggs}$)
80
60
40
20
0
ns
ns
ns
ns
ns
ns
ns
ns
*
****
****
C=10 C=13 C=13 C=13 C=12 C=6 C=17 C=14 C=8 C=10 C=12 C=12
water
5FU 12
5FU 37
5FU 111
FU 333
U 1000
DMSO
BAC 12
BAC 37
BAC 111
BAC 333
BAC 1000

E
Larvae accumulation ($m_{larvae}$)
60
50
40
30
20
10
0
ns
*
****
****
**
*
ns
ns
ns
****
C=10 C=13 C=13 C=13 C=12 C=6 C=17 C=14 C=8 C=10 C=12 C=12
water
5FU 12
5FU 37
5FU 111
5FU 333
5FU 1000
DMSO
BAC 12
BAC 37
BAC 111
BAC 333
BAC 1000

F
Larvae max. size ($µm^2$)
30000
25000
20000
15000
10000
5000
0
ns
ns
****
****
**
ns
ns
ns
ns
****
C=10 C=13 C=13 C=13 C=12 C=6 C=17 C=14 C=8 C=10 C=12 C=12
water
5FU 12
5FU 37
5FU 111
5FU 333
5FU 1000
DMSO
BAC 12
BAC 37
BAC 111
BAC 333
BAC 1000

**Figure S2 - Additional endpoints following treatment with 5-FU and BAC.**

A) Growth dynamic based on length measurements (rlength). Datapoints correspond to rlength values for individual worms. B) Worm maximum area (Karea) reached under different conditions. Datapoints represent Karea values for individual worms. C) Growth dynamic based on worm area measurements (rarea) under 5-FU or BAC treatment. Datapoints correspond to the rarea values for individual worms. D) Egg-laying rate per day, extracted from linear regression on egg counts for the first 12 h after teggs at the chamber level and normalized to the number of worms in the chamber. E) Larvae accumulation (mlarvae), normalized to the number of worms per chamber and extracted from linear regression on larvae counts over time. F) Larvae maximum size per chamber and condition. For all panels, Mann-Whitney U tests were applied to compare each compound condition with its corresponding control.
